# AZD5438 offers Neuroprotection in Parkinson’s disease models through adaptive kinome remodelling and mitochondrial protection

**DOI:** 10.64898/2026.12.16.774713

**Authors:** Nur Izzah Farhana Mohamad Azhar, Gongyu Shi, Iuliana Macovetchi, Tanvi Khokhawat, Kevin Kemp, Oscar Cordero-Llana, James B Uney

## Abstract

We previously reported that AZD5438, a GSK-3α/β and cyclin-dependent kinases (CDKs) inhibitor, protects against rotenone-induced mitochondrial damage and apoptosis in cellular models of Parkinson’s disease (PD). In this study, we investigated the mechanism by which AZD5438 acts and using transmission electron microscopy we showed that AZD5438 preserved mitochondrial network complexity and cristae structure. Mechanistically, AZD5438 suppressed stress-induced mitochondrial fission by reducing DRP1 phosphorylation at Ser616 and its recruitment to mitochondria, without affecting OPA1-mediated fusion. Additionally, kinome profiling revealed that AZD5438 modulates a spectrum of stress-responsive kinases, including pathways involved in oxidative and inflammatory signalling. Importantly, in a rotenone-induced PD mouse model, AZD5438 significantly preserved dopaminergic neurons and maintained neuronal morphology in the substantia nigra pars compacta. Together, these findings suggest that AZD5438 confers mitochondrial protection through coordinated regulation of DRP1-mediated mitochondrial dynamics and kinase-mediated stress response signalling, highlighting its potential as a therapeutic agent for PD.

## Introduction

Mitochondria are essential for ATP production, redox balance, and stress signalling and hence are vital for cell viability. A decline in the function of mitochondria in nigral dopaminergic neurons caused by structural and/or molecular changes is strongly associated with the aetiology of Parkinsonism disease [1]. One of the key structural features of mitochondrial dysfunction is the disruption of inner membrane architecture, particularly the cristae, where respiratory chain complexes reside and drive oxidative phosphorylation [2]. Stressors such as toxins or nutrient deprivation can induce mitochondrial fragmentation, cristae disorganization, and membrane potential collapse, events that often precede apoptosis [3] [4]. These vulnerabilities are exacerbated during aging and are associated with dopaminergic neuronal death in PD [5] [6] [7, 8] [9]. The molecular regulation of mitochondrial fission and fusion maintains a healthy population of mitochondria and allows adaptation to cellular metabolic demands [10]. However, excessive activation of DRP1 (a GTPase that regulates fission) promotes pathological fragmentation, energy failure, and increased susceptibility to mitophagy or apoptosis [11]. DRP1 also holds pathological relevance in Alzheimer’s disease, where it aberrantly interacts with hyperphosphorylated tau and contributes to mitochondrial dysfunction [12]. DRP1 activity is regulated by phosphorylation at Ser616, which enhances its recruitment to the outer mitochondrial membrane. There, it interacts with cardiolipin-rich domains and drives membrane constriction and fission [13]. This fission process can also affect inner membrane architecture by disrupting interactions with fusion machinery such as OPA1, a dynamin-like GTPase located in the inner mitochondrial membrane[14]. OPA1 exists in long (L-OPA1) and short (S-OPA1) isoforms; L-OPA1 is required for inner membrane fusion and cristae maintenance, while conversion to S-OPA1 often reflects impaired fusion and increased fragmentation [14]. Maintaining a balanced L-OPA1/S-OPA1 ratio, along with tightly regulated DRP1 activity, is therefore essential for preserving mitochondrial integrity and function under both basal and stress conditions [15].

Evidence suggests that sustained activation of mitochondria driven stress-responsive signalling pathways may be a primary mechanism driving neurodegeneration [16] [17]. For example, environmental toxins such as rotenone cause PD-like pathology by impairing the electron transport chain (ETC), reducing ATP levels, and triggering mitochondrial fragmentation. In response, neurons and supporting glia cells activate compensatory kinase signalling cascades including mTOR/AMPK and MAPK pathways [18] [19], to promote energy adaptation and facilitate cell survival. However, sustained or dysregulated activation of these pathways can exacerbate mitochondrial dysfunction, leading to a feed-forward cycle of metabolic instability and cell death.

AZD5438 is a small-molecule inhibitor initially developed to target cyclin-dependent kinases CDK1, CDK2, and CDK9 in cancer, but it also exhibits broader kinase inhibition and anti-apoptotic effects [20]. Furthermore, recent studies have shown AZD5438 can promote mitochondrial function and neuronal survival [20] [21]. To investigate these actions further we used human neuroblastoma and neuroglioma cell lines exposed to mitochondrial toxins. We demonstrate that AZD5438 prevented mitochondrial fragmentation, increased mitochondrial cristae, and reduced apoptotic signalling. AZD5438 alone also enhances inner mitochondrial membrane integrity, suggesting it promotes mitochondrial function under basal conditions. Through biochemical assays and kinase profiling, we showed that AZD5438 selectively attenuates stress-induced DRP1 phosphorylation and modulates key nodes in kinase signalling networks, including CDKs, GSK3 and MAPKs, in a stimulus-specific manner. Finally, using a rotenone-induced mouse model of PD, we showed that AZD5438 protected nigral dopaminergic neurons. Together, our findings suggest that the broad actions of AZD5438 make it a promising treatment for Parkinsons disease.

## Results

### AZD5438 protects cells from damage mediated by mitochondrial toxins

We have previously shown that 250nM AZD5438 mediated significant anti-apoptotic and protective effects against CCCP-induced mitochondrial stress in H4 neuroglioma cells without altering cell viability [20, 22]. To confirm this protective action, we exposed SH-SY5Y neuroblastoma cells to the PD associated toxin, rotenone. Flow cytometry viability assays using Zombie NIR found AZD5438 significantly protected SH-SY5Y cells from rotenone-induced cell loss and apoptosis (**Fig.1 A,B**) and preserved mitochondrial abundance, as indicated by Mitotracker staining (**Fig.1 C,D**). Notably, AZD5438 alone also increased total mitochondrial area (**Fig. 1 D**) and mtDNA copy number (**Sup Fig. 1**), suggesting enhancement of mitochondrial biogenesis or dynamics

**Figure 1.**
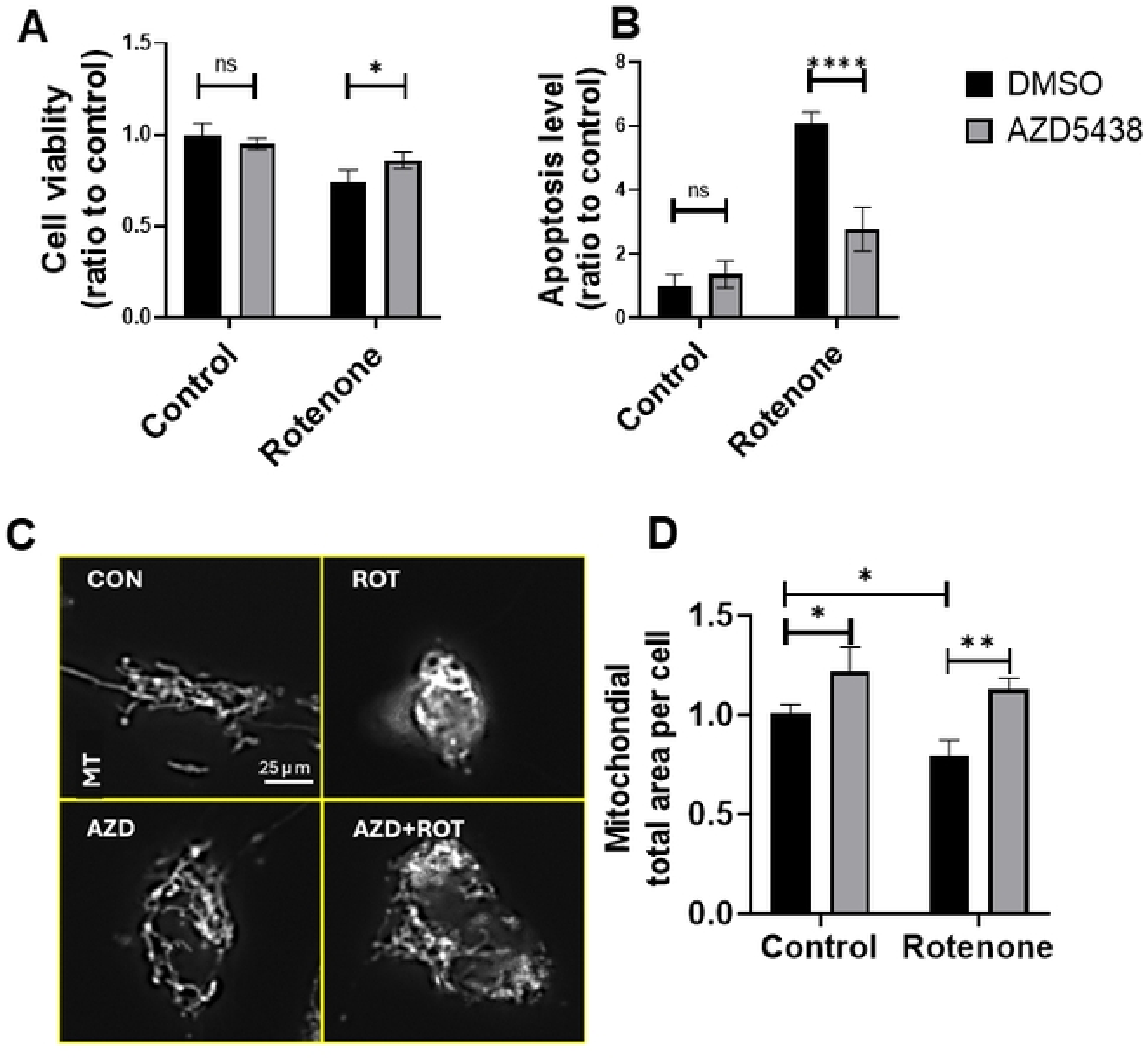
AZD5438 protects SH-SY5Y cells against the PD-associated mitochondrial toxin rotenone. Flow cytometry using Zombie NIR was used to assess cell viability. (A) Rotenone significantly reduced cell viability when compared to DMSO control which was partially reverted by AZD5438. (B) Rotenone significantly increased the percentage of apoptotic cells whilst AZD5438 mediated a significant ant-apoptotic effect. Means ± SEM of n=4 independent experiments. (C) Photomicrographs of cells stained with Mitotracker and treated with AZD5438 and rotenone, (D) AZD5438 prevented the loss in mitochondrial area caused by rotenone and was also able to significantly increase mitochondrial area in control cells. Graphs show mean ± SEM of n=3 independent experiments, data are displayed as *p<0.05, ** p<0.01, ****p<0.0001. Statistical analysis was carried out by Two-way ANOVA with Tukey’s multiple comparisons test.

### AZD5438 increases mitochondrial cristae

To investigate how AZD5438 alone may be increasing mitochondrial area we used Translocase of Outer Mitochondrial Membrane 20 (TOMM20) immunofluorescent labelling of H4 cells and subsequent high-content imaging using a SP8 Leica confocal microscope. Using the Mitochondrial Analyzer plugin in FIJI (workflow shown in **Sup Fig. 2A–D)**, we found AZD5438 significantly increased total mitochondrial area and network complexity, including branching and junction metrics (**Fig. 2A, B**). Given that cristae are an indicator of mitochondrial health and function, we used transmission electron microscopy (TEM) to assess mitochondrial structure and number following treatment with AZD5438 using the ModularImageAnalysis (MIA) plugin in FIJI (Figure S4E). We again found that AZD5438 significantly increased mitochondrial area in H4 cells and importantly, AZD5438 increased cristae content—quantified as increased cristae number, area, and density per mitochondrion (**Fig. 2C, D; & Sup Fig. 3E**).

**Figure 2.**
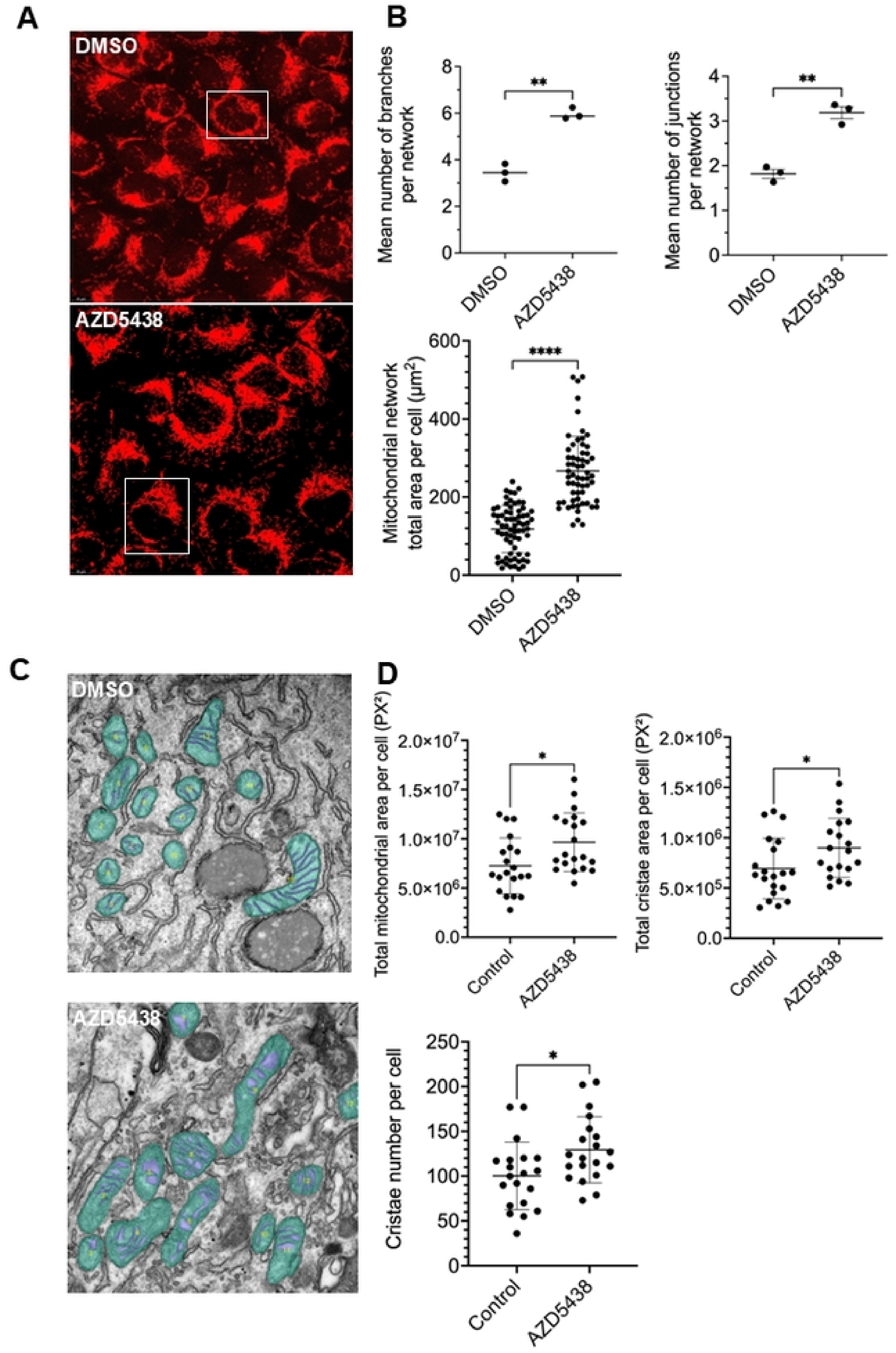
The effect of AZD5438 on mitochondrial complexity. (A) Representative TOMM20 immunostaining (red) of mitochondria in cells treated with DMSO and AZD5438 for 24 h. (B) Mitochondrial area was quantified by analysing TOMM20 fluorescent signal distribution. The Mitochondrial Analyzer Plugin was used to assess mitochondrial network morphology. AZD5438-treated cells showed a significant increase of total mitochondrial area compared to control. AZD5438 treatment also led to a significant increase in the mean number of mitochondrial branches and junctions per network compared to control. Graphs show mean+SEM of n=3independent experiments. Unpaired Two-tailed test with Welch’s correction. **p<0.01, ***p<0.001, **** p<0.0001. (C) Representative transmission electron micrographs of mitochondria in cells treated with either DMSO or AZD5438. Individual cristae within mitochondria are shaded in purple. (D) AZD5438-treated cells exhibited a higher total mitochondrial area (t=2.604, df=37.90, p=0.0131), total cristae area (t=2.604, df=37.90, p=0.0380), and cristae number per mitochondrial section (t=2.604, df=37.90, p=0.0177) compared to control. (E) No significant changes in cristae density and circularity index between AZD5438 and control (t=2.604, df=37.90, p=0.1226). Graphs show mean±SD of n=4 independent experiments. ns: not significant p> 0.05, *p<0.05. Scale bars = 500 nm.

**Figure 3.**
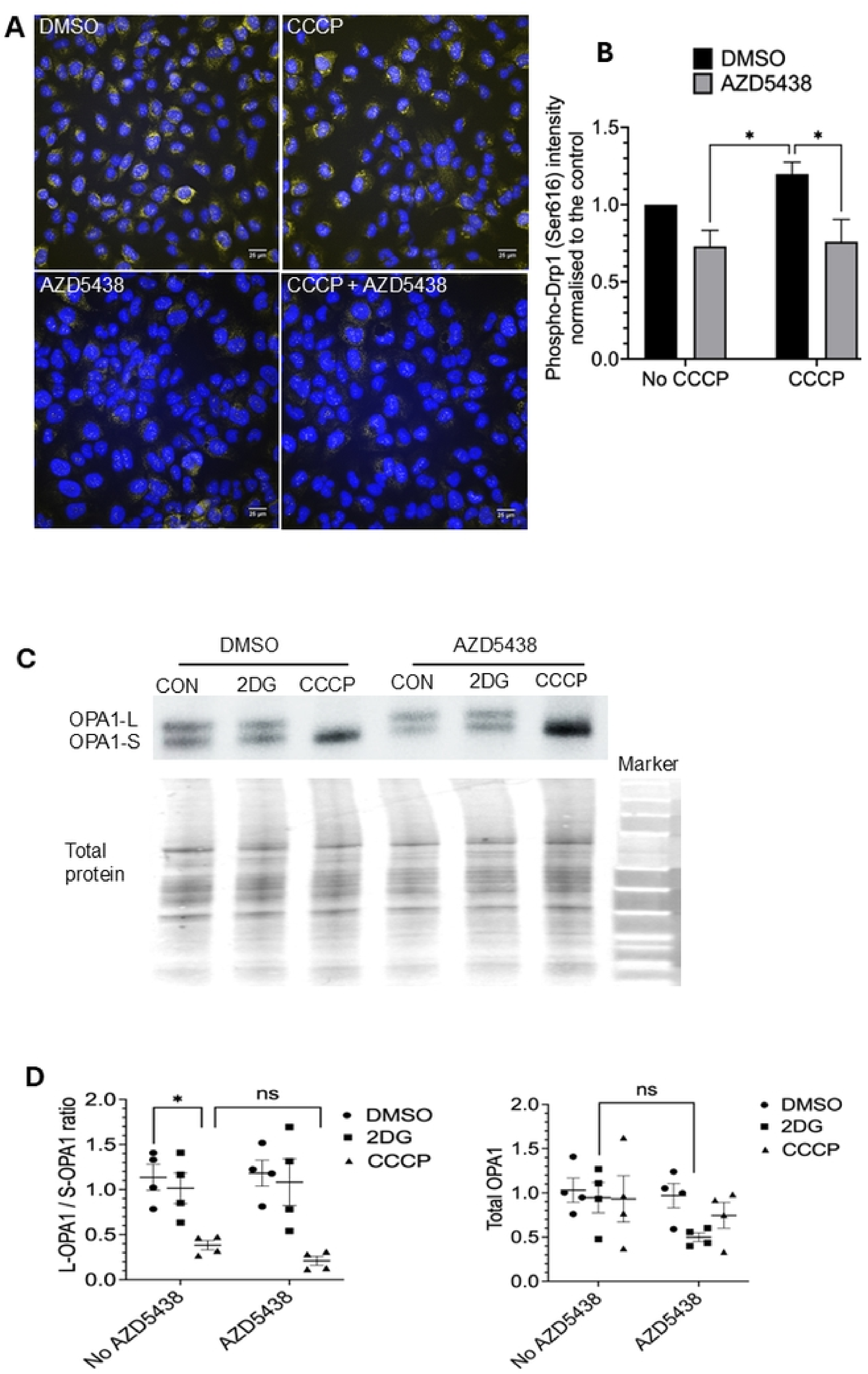
AZD5438 regulates Drp1 (Ser616) phosphorylation independent of OPA1 cleavage. (A) Representative images taken by the IN-Cell Analyzer 2200 showing immunostaining for phospho-Drp1(Ser616) imaged at 40× magnification for high content analysis. Scale bars are 25 μm. (B) Bar graph shows CCCP significantly increased phospho-Drp1 (Ser616) when compared to AZD5438 alone. AZD5438 significantly inhibited the CCCP mediated increase in CCCP-induced phospho-Drp1 (Ser616). Graphs show mean±SEM of n=3 independent experiments, *p<0.05. (C) Representative Western blots showing levels of long OPA1 (L-OPA1; upper bands) and short OPA1 (S-OPA1; lower bands) in protein lysates following the indicated treatments. S-OPA1 is produced following the from proteolytic cleavage of L-OPA1, often mediated by OMA1 under stress conditions (e.g., CCCP treatment). Total protein loaded was assessed using No-StainTM protein labelling reagent. (D) Quantification of L-OPA1/S-OPA1 band intensity and total OPA1 intensities normalised to total protein. Data showing CCCP treatment significantly reduced L-OPA1/S-OPA1 ratio (p=0.011), AZD5438 treatment had no effect on L-OPA1/S-OPA1 ratios and did not alter the effect of CCCP (or for comparison 2DG) on reduced L-OPA1/S-OPA1 ratios. Statistical analysis performed using Three-way ANOVA followed by Tukey’s multiple comparisons test. Graphs show mean±SEM from n=4 independent experiments. ns: not significant, *p<0.05.

### AZD5438 inhibits DRP1 phosphorylation

Mitochondrial cristae remodelling under stress conditions is governed by proteins such as DRP-1 and OPA1, which control mitochondrial fission and fusion respectively, [23]. DRP1-mediated fission (activated by its phosphorylation at Ser616 and translocation to the mitochondrial membrane) [23], was therefore evaluated by measuring DRP-1 phosphorylation under CCCP-mediated stress conditions [24]. We examined phospho-DRP1 (Ser616) localization with TOMM20, under CCCP-induced stress conditions [25]. We found that treatment with AZD5438 alone significantly reduced the colocalization of DRP1 with TOMM20 (**Sup Fig.3 A,B**). Moreover, immunofluorescence quantification using high-content imaging showed AZD5438 blocked the CCCP-induced DRP1 phosphorylation at Ser616 (**Fig.3 A,B**). We also evaluated the ratio of OPA1 long and short protein isoforms to monitor OPA-1 activated mitochondrial fusion [26]. We found CCCP but not 2-deoxyglucose (2-DG) a non-mitochondrial stressor [27], reduced the long/short OPA1 isoform ratio but AZD5438 did not prevent this activation. Furthermore, AZD5438 did not alter total OPA1 levels under any of the conditions measured (**Fig. 3C, D**). These results suggest that AZD5438 may modulate mitochondrial dynamics by inhibiting DRP1 phosphorylation, and it does not act on OPA1-dependent fusion.

### AZD5438 reprograms stress-responsive kinase networks

AZD5438 is a potent CDK and GSK kinase inhibitor and it could therefore exert its action via multiple pathways. For example, DRP1 may be phosphorylated by CDK1, CDK5, and ERK1/2 all of which are potentially regulated by AZD5438. Therefore, to investigate the action of AZD5438 on pan-kinase activity we used the PamChip platform. The PamChip arrays encode peptides of known serine/threonine kinase (STKs) and tyrosine kinase (PTKs) phosphorylation sites and thereby allow quantification of kinase activity via phosphorylation-specific fluorescent antibodies. We then compared kinase activity in untreated control cells to cells exposed to CCCP mediated mitochondrial stress and cells exposed to a 2DG-glycolytic stress. Protein lysates from treated cells were incubated on PamChips, and signal intensities were captured during flow-through and analysed using BioNavigator software to read upstream kinase activity (**Sup Fig. 4A**). All samples passed quality control thresholds (**Sup Fig. 4B**), and ComBat correction along with log₂ transformation confirmed reproducible and even signal distribution across groups, with no significant outliers (**Sup Fig. 4C, D**).

**Figure 4.**
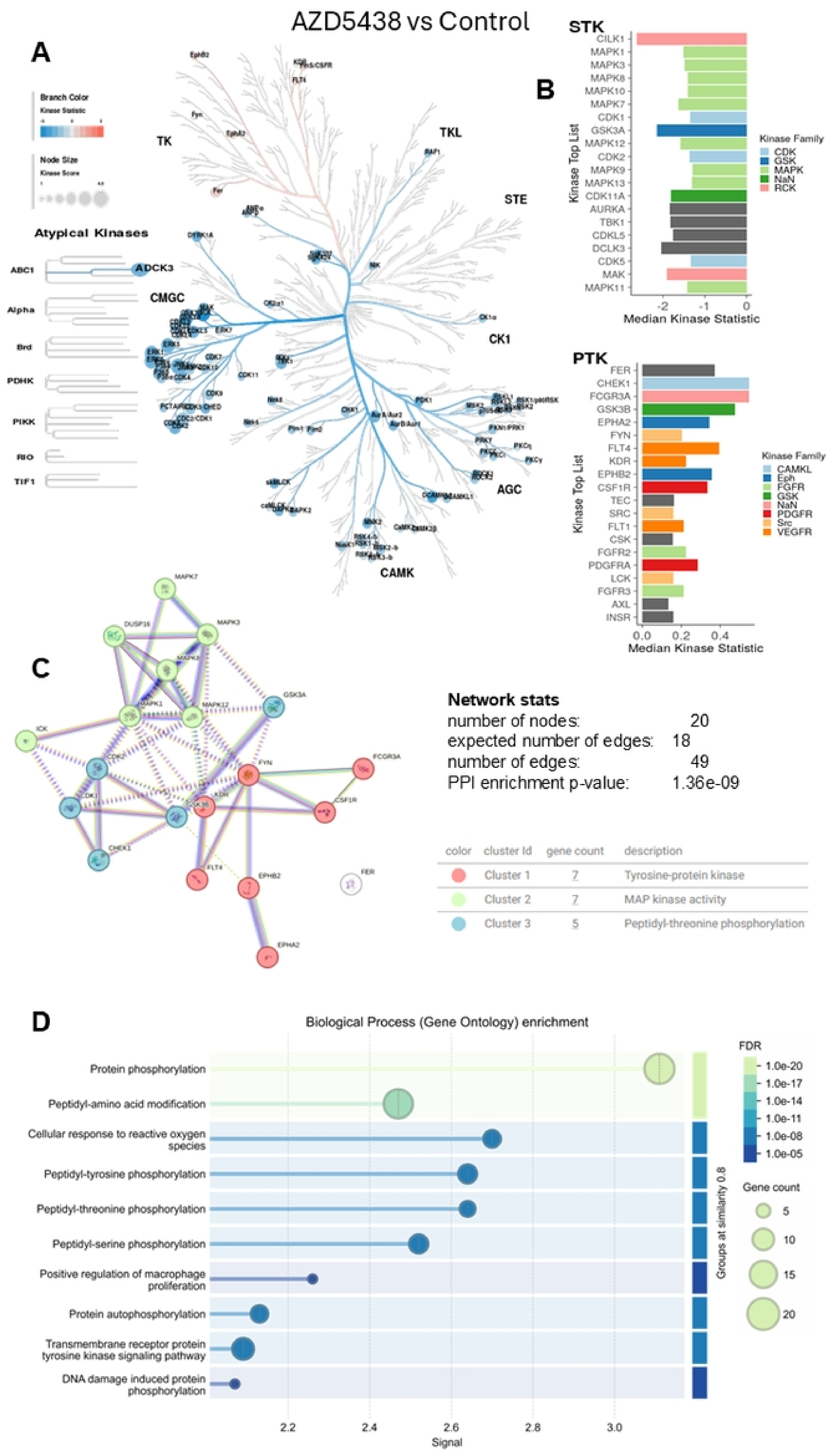
AZD5438 modulates the activity of multiple kinases involved in cellular stress response. (A) Kinome tree visualisation of the kinase activity profiling. Each node represents an individual kinase, grouped based on sequence homology. Colours represent the change in kinase activity (blue = downregulated, red = upregulated), and node size corresponds to the statistical significance of the change. The tree highlights differential activity across major kinase families including AGC, CAMK, CMGC, TK, TKL, STE. (B) Kinase score plots are colored by kinase family. The score plots show the top 20 kinases, regardless of the kinase scores. When a kinase family is represented by only 1 kinase from the Top 20 list, the bars are coloured grey. Kinase Statistic: represents the direction of effect: the change in kinase activity in a Test condition (T) compared to a Control condition (C). < 0 means inhibition, > 0 means activation in T versus C. The Kinase Statistic is the median of the Peptide Statistics of the set of peptides that a kinase can phosphorylate, data shown by fold change. (C) Functional enrichment visualisation and PPI enrichment analysis. (D) Biological process enrichment showing cellular response to reactive oxygen species.

Differential phosphosite analysis using t-tests or ANOVA-Dunnett tests revealed that treatment with AZD5438 alone (compared to DMSO control) predominantly downregulated STK-mediated phosphorylation (**Sup Fig. 5A**). To identify the specific kinases altered by AZD5438, Upstream Kinase Analysis (UKA) was performed, leveraging known kinase-substrate databases. The top 10 kinases with scores >1.3 were summarized (Sup Fig. 6B). A kinome tree visualization revealed widespread suppression of kinase activity across CMGC, CAMK, and AGC families following AZD5438 treatment (**Fig. 4A**), suggesting a broad inhibitory effect on stress-responsive and cell cycle-related kinases. In contrast, modest activation was observed in a subset of tyrosine kinases, potentially indicating the activation of compensatory signalling pathways. Notably, ADCK3 (COQ8A), a kinase critical for mitochondrial function, was also downregulated. Furthermore, the ranking and visualization of kinase scores confirmed that the known AZD5438 targets CDK1, CDK2, CDK5, and GSK3A where amongst the most suppressed. Unexpectedly, however, several MAPKs (MAPK1/ERK2, MAPK3/ERK1, and MAPK7/ERK5) were also significantly downregulated, suggesting mechanisms of action that were previously unknown (**Fig. 4B**). Kinases such as FER, CHEK1, and FCGR3 were also activated, and these kinases are known to be important in the cellular adaption to stress. Together, these data suggest that the coordinated regulation of CDKs, GSK3, and MAPKs contributes to the protective profile of AZD5438. To determine whether these kinase targets are functionally connected, we performed a protein-protein interaction (PPI) network analysis using STRING. There was a significant PPI enrichment (p = 1.36 × 10⁻⁹) that revealed interconnected clusters enriched in tyrosine kinase signalling, MAPK activity, and peptidyl-threonine phosphorylation (**Fig. 4C**). Gene ontology (GO) analysis also showed enrichment in biological processes related to protein phosphorylation, response to reactive oxygen species (ROS), macrophage proliferation, and DNA damage-induced signalling **(Fig. 4D)**—consistent with AZD5438’s cytoprotective effects previously reported in our study ([20]). The positive regulation of macrophage proliferation and DNA damage induced protein phosphorylation may also contribute to AZD5438’s protective profile (**Fig.4 D**).

**Figure 5.**
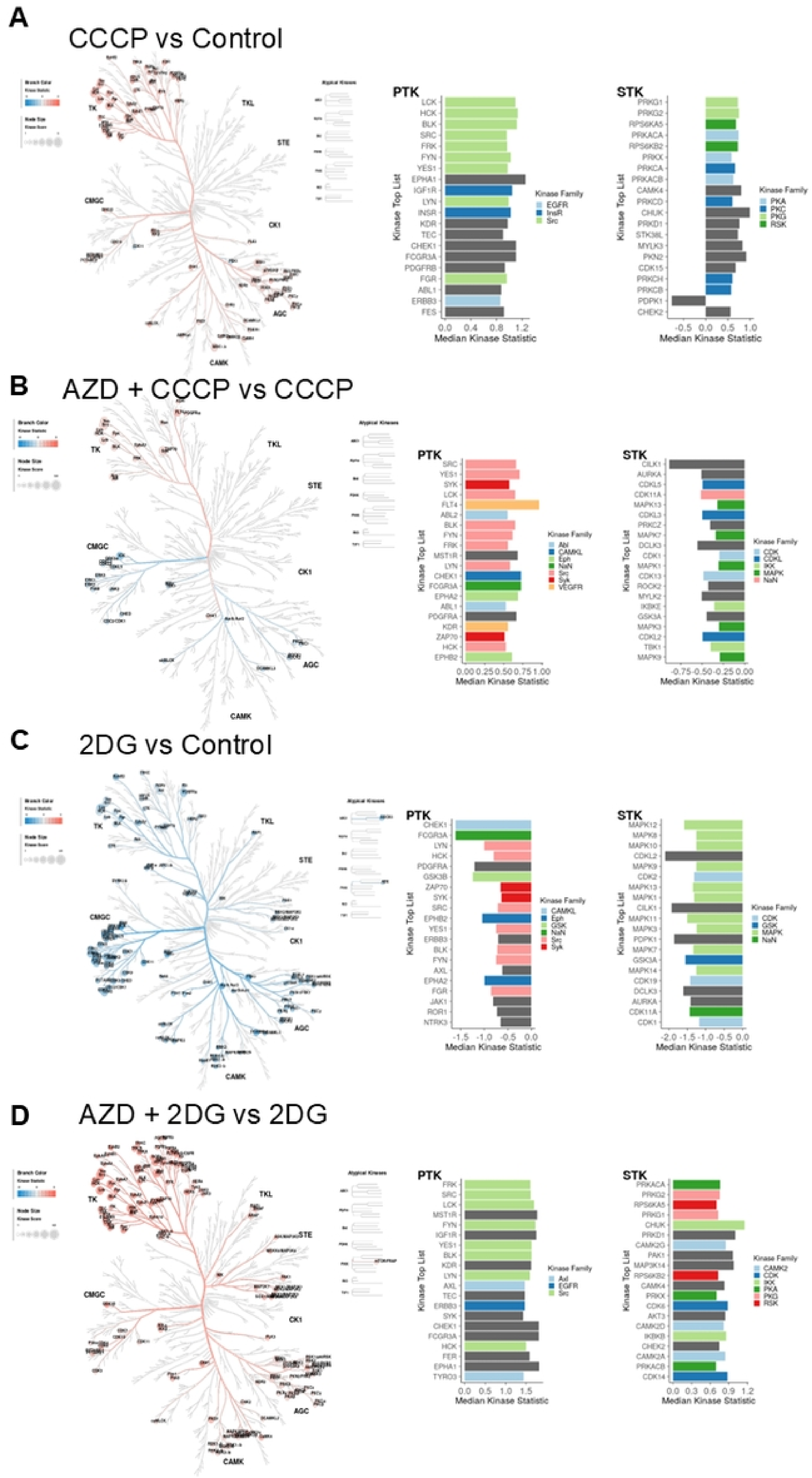
AZD5438 regulates multiple kinases activities that are induced by cellular energetic stress conditions. Comparative kinase activity patterns in coral trees and kinase score plots across all treatments, illustrating the dynamic effects of AZD5438 in response to distinct energetic stress conditions – (A-B) mitochondrial or glycolytic (C-D).

**Figure 6.**
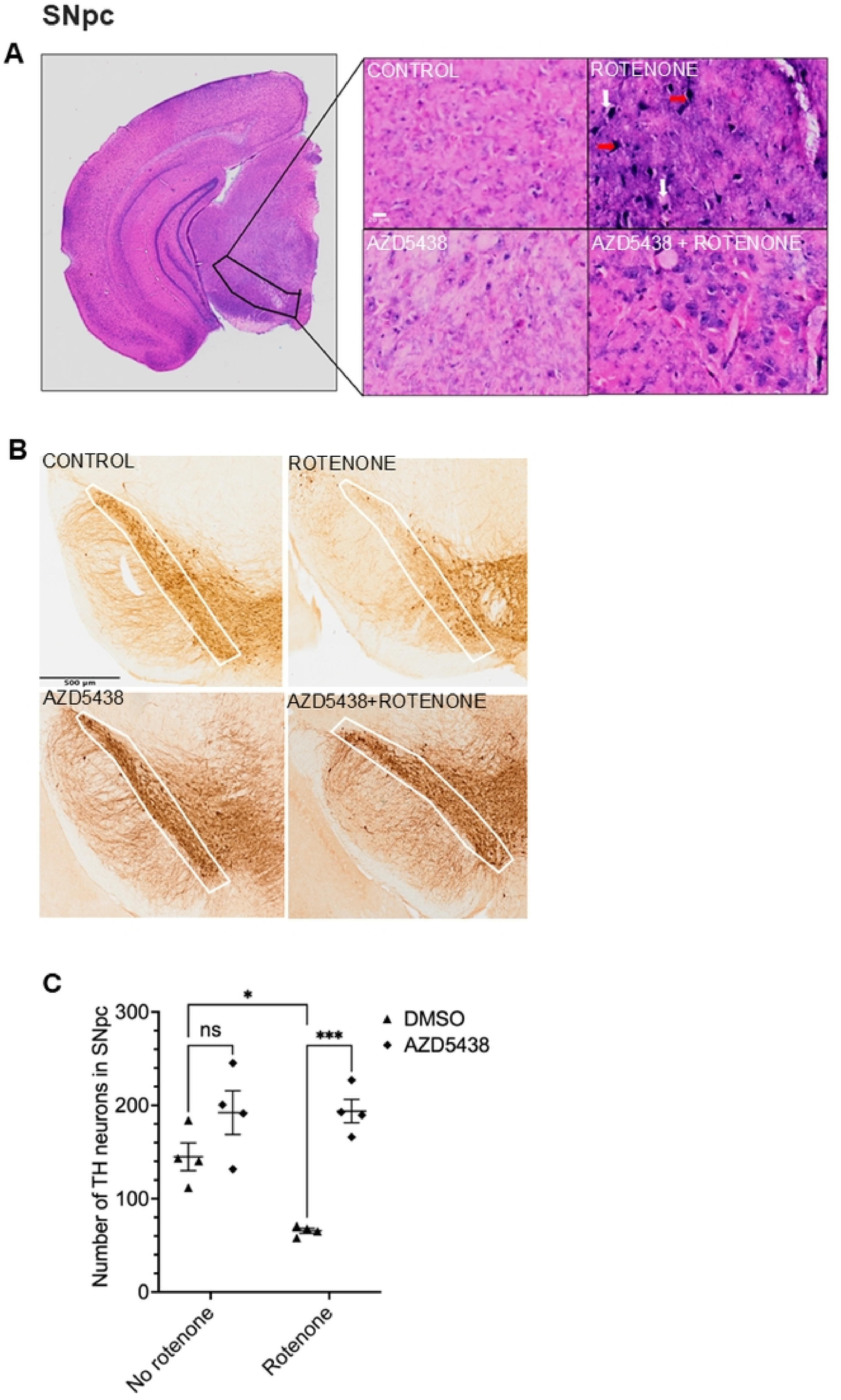
AZD5438 protects dopaminergic neurons in the substantia nigra pars compacta (SNpc) against rotenone toxicity. (A) Images of 40 µm coronal sections H&E stained sections. The controls show that the cells in the SNpc have a normal histology (neurons have a round to oval shaped nucleus with a single prominent nucleolus and background intensity staining). SNpc of rotenone treated mice show neurons with hyperstained, irregularly shaped and pyknotic nuclei (red arrows) and vacuolisation (white arrows). AZD5438 protected cells from treatment with rotenone (as evident from the decrease in vacuolisation and pyknosis) and treatment with AZD5438 alone mediated no adverse effects. Scale bar is 20 μm. (B) Representative DAB-stained images of SNpc in C57BL/6J mice following treatment with rotenone and AZD5438. Treatments are described in Supp. Figure 6. (C) Rotenone significantly reduced the number of TH-positive neurons in the SNpc compared to the control (p=0.014), while AZD5438 significantly inhibited Rotenone-induced toxicity (p=0.0003). Graphs show mean ± SEM of n=4 mice. Statistical analysis was carried out by using Two-way ANOVA with Tukey’s multiple comparisons test. *p<0.05, ***p<0.001. Scale bar is 500 μm.

Since both CDKs and MAPKs play crucial roles in cellular responses to metabolic stress [28] [29] [30], we next evaluated whether AZD5438 reprograms kinase networks in response to metabolic insults. We used CCCP to uncouple oxidative phosphorylation and for comparison 2DG to inhibit glycolysis. As expected, 2DG and CCCP each induced distinct patterns of phosphosite regulation compared to control. Importantly, AZD5438 markedly altered these stress-induced phosphorylation profiles (**Sup Fig. 5A**). Specifically, CCCP alone activated 46 phosphosites; while AZD5438 plus CCCP activated 111 and suppressed 20. 2DG alone suppressed 62 phosphosites, whereas treatment with 2DG plus AZD5438 activated 101 and suppressed 39. CCCP alone activated kinases across similar families (TK, CMGC, CAMK, AGC) (**Fig. 5C**). AZD5438 co-treatment attenuated this activation, particularly reducing the activity of CMGC and AGC kinases and partially suppressing TK signalling **(Fig. 5D**). Conversely, UKA and kinome tree visualizations illustrated that 2DG treatment alone suppressed kinases across TK (Lyn, Fyn), CMGC (ERKs, CDKs, GSK3), CAMK (RSKs, MAPKs), and AGC (ROCKs, p70S6K) families (**Fig. 5A**). Co-treatment with AZD5438 reversed this suppression, restoring kinase activity broadly across these families (**Fig. 5B**). The unique kinase activities mediated by AZD5438 under conditions that promote mitochondrial stress vs glycolytic stress, reflect the differential kinase response of cells to specific stressors and the kinase targeting profile of AZD5438. Hence, the unique AZD5438 adaptive reprogramming profiles under non-stress and mitochondrial stress conditions may be key to its broad neuroprotective actions.

### AZD5438 prevents rotenone mediated damage to nigral dopaminergic neurons

We previously reported AZD5438 protected human iPSC derived midbrain dopaminergic neurons from the pesticide rotenone, a toxin that inhibits mitochondrial complex 1 and causes a parkinsonian syndrome. In this study we investigated AZD5438’s protective effects in a rotenone mouse model of PD [31]. Haematoxylin and eosin staining revealed that treatment with rotenone caused nuclear condensation and morphological disruption in the substantia nigra pars compacta (SNpc). However, treatment with AZD5438 prevented the rotenone mediated damage as indicated by preserved tissue integrity and cellular morphology (**Fig. 6A**). Immunohistochemistry for tyrosine hydroxylase (TH) a marker of dopaminergic neurons, showed rotenone markedly reduced TH-positive neurons in SNpc **(Fig. 6 B, C)**. AZD5438 alone had no adverse effect and showed a trend toward increased TH-positive neurons. Importantly, treatment with rotenone and AZD5438 significantly preserved dopaminergic neuronal number compared to rotenone alone **(Fig. 6 B, C)**. We also examined tissue morphology and TH-positive fibre density in the striatum to evaluate the impact on dopaminergic terminals, and no detectable change was found (**Sup Fig 6. D,E,F**).

## Discussion

A key finding of this study is that AZD5438 mediates the dynamic preservation of mitochondrial architecture. In cellular models exposed to mitochondrial stressors such as CCCP or rotenone, which typically induce fragmentation, cristae disorganization, and loss of membrane potential, AZD5438 effectively prevented these structural disruptions. Notably, AZD5438 also enhanced cristae density and matrix integrity in the absence of external stress, suggesting its targets have a role in actively reinforcing the inner mitochondrial membrane. This is particularly significant feature in relation to the treatment of PD given that cristae remodelling and membrane disintegration are common features of mitochondrial decline during aging. Such degradation not only compromises energy production but also contributes to the initiation of apoptosis and inflammation[8] [9]. Therefore, by enhancing and protecting mitochondrial structure under basal and stress conditions respectively, AZD5438 may counteract age-related mitochondrial functional decline and associated neurodegeneration.

Mechanistically, cristae remodelling is regulated by factors including OPA1, the MICOS complex, and cardiolipin. Although AZD5438 did not overtly affect OPA1 processing, preservation of cristae suggests stabilization of mitochondrial membrane potential and potential modulation of upstream cristae-shaping regulators. Our data showed AZD5438 reduced Ser616 phosphorylation and decreased activated of DRP1 mitochondrial translocation, directly interfering with fission execution [11] [32]. Hence, AZD5438 might maintain mitochondrial structure via its targeting of fission protein DRP1 [13]. Transient mitochondrial fission can serve as an adaptive response during acute stress of nerve injury [33]. However, chronic/excessive fission leads to mitochondrial fragmentation, diminished bioenergetics, and primes cells for damage associated mitophagy or apoptosis, which occurs frequently in ageing and neurodegeneration [34] [35]. Pharmacological targeting of DRP1 has emerged as a therapeutic strategy in age-related diseases [36] [37] [38], but global inhibition of DRP1 can disrupt mitochondrial dynamics homeostasis and inadvertently alter mitochondrial fusion regulators such as Mitofusins and OPA1, sometimes worsening mitochondrial dysfunction [39]. AZD5438’s selective suppression of stress-induced DRP1 phosphorylation may represent a promising therapeutic approach: it preserves mitochondrial integrity without broadly impairing dynamic remodeling, thus potentially preventing or delaying damage while allowing cellular adaptation in degenerative contexts.

Our kinome profiling provides further mechanistic insight into the actions of AZD5438. While originally developed as a CDK1/2/9 inhibitor, AZD5438 exerts broader inhibitory effects, including on mitochondrial-relevant kinase networks. Notably, suppression of ADCK3 (COQ8A), a mitochondrial kinase essential for CoQ10 biosynthesis. This may appear paradoxical given CoQ10’s role in electron transport and redox balance [40]. However, in acute ETC disruption, as observed in disorders such as multiple system atrophy (MSA), dysregulated CoQ10 metabolism is linked to impaired complex II/III activity, increased complex I/IV activities, and elevated oxidative stress [41], suggesting stress-induced ADCK3 upregulation may be detrimental. By tempering this, AZD5438 may stabilise redox fluxes and prevent ROS amplification, supporting mitochondrial homeostasis under metabolic challenge. Furthermore, AZD5438 mediated the stress-specific sculpting of kinase signalling. While its action under CCCP broadly attenuated stress-induced kinase activations, its profile under 2DG–mediated glucose restriction selectively suppressed ERK5, p38, and CaMK family members. These results reflect the differential targeting of the kinases expressed under stress conditions. It is also possible that AZD5438 itself alters the kinase response of cells when they are exposed to specific stressors. Such context-dependent modulation is especially relevant in PD where neurons are exposed to age-related oxidative, metabolic, and inflammatory stressors that decrease mitochondrial function. In this regard, we report that AZD5438 when used at a well-tolerated low dose (compared to doses used in cancer treatments) protected nigral dopaminergic neurons following the in vivo exposure of animals to the parkinsonian toxin, rotenone. This neuroprotective action suggests that other multi-kinase inhibitors currently being used in the treatment of cancers [42] [43], may also have potential as neuroprotective agents. Indeed, emerging evidence places CDKs, GSK3, and MAPKs at the interface of bioenergetic stress, mitochondrial dynamics, and neuronal health [44] [45] [46]. Given that the kinase targets of AZD5438 are key regulators of both apoptotic and inflammatory signalling [47] [48], it is plausible that AZD5438 simultaneously modulates these interlinked processes, potentially interrupting their pathological crosstalk with mitochondria. Further studies could clarify how AZD5438 kinase inhibition influences this interplay and protects against broader oxidative and inflammatory stresses relevant to neurodegeneration. Moreover, its effects on lysosome-mediated quality control are also of interest. CDK9, a known target of AZD5438, regulates TFEB nuclear translocation-a master transcription factor for lysosomal biogenesis [49]. This raises the possibility that AZD5438 may improve lysosomal function, which is frequently impaired in PD, especially in models with GBA1 or LRRK2 mutations[50] [51]). Finally, although AZD5438 was previously discontinued in oncology trials due to pharmacokinetic limitations [52], its effectiveness at preventing dopaminergic neuronal loss at very low doses suggests it has the potential to treat Parkinson’s.

In summary, our study identifies AZD5438 as a mitochondrial-protective kinase modulator preserving neuronal viability under bioenergetic stress. Through coordinated suppression of pathological mitochondrial fission, preservation of cristae architecture, and context-specific kinase network modulation, AZD5438 exhibits a distinct multifaceted therapeutic profile. These findings support the use of AZD5438 to treat Parkinson’s and highlight the potential of repurposing multi-kinase inhibitors with established safety for complex diseases.

## Materials and Methods

### Human cell line culture

Human neuroglioma H4 cells and naïve SH-SY5Y human neuroblastoma cells were maintained in high glucose (25 mM) Dulbecco’s Modified Eagle’s Medium (DMEM; Sigma), and DMEM/F-12 medium (Sigma) respectively. All media were supplemented with 10% (v/v) foetal bovine serum (FBS; Thermo Fisher Scientific), 1% (v/v) L-glutamine, 100 U/ml penicillin, and 0.1 mg/ml streptomycin. Cells were cultured under sterile conditions using standard aseptic techniques and maintained at 37 °C in a humidified incubator with 5% CO_2_.

### Cell viability and apoptosis assay

H4 EGFP-Parkin neuroglioma cells cultured in 6 well plates were treated with rotenone for 24 h in the presence of 0.25 µM AZD5438 or vehicle control (DMSO). On the day of flow cytometry analysis, cells were dissociated using 1% (v/v) Trypsin EDTA (Sigma-Aldrich), centrifuged at 1,200 × g, for 2 min at 22 °C, and washed once with PBS. Cell viability was assessed using Zombie NIR^TM^ dye (BioLegend) according to the manufacturer’s instructions. Briefly, cells were incubated with the dye for 15 min at 37 °C protected from light, followed by fixation in 4% (w/v) paraformaldehyde (PFA) for 5 min at 37 °C. Cell nuclei were stained with Hoechst 33342 (Merck) at a final concentration of 1 μg/ml. Cells were then pelleted, washed, and resuspended as a single-cell suspension in 100 μl of PBS before transfer to flow cytometry tubes. Data were acquired using a NovoCyte flow cytometer. Zombie NIR^TM^ dye was excited laser at 746 nm and detected in a channel comparable to APC/Cy7. Acquisition was stopped after collection of 20,000 single cell events or a sample volume of 80 μl. Data were analysed using NovoExpress software (version 1.5.6), and cell viability was quantified as the percentage of live cells.

### Microscopy

#### Automated widefield cell imaging

For high-content imaging, H4 cells were seeded into black walled 96 well plates (Corning 3904 or Greiner 655090) and analysed using the IN Cell 2200 Analyzer. Following drug treatment, cells were washed once with PBS and fixed with 4% (w/v) PFA in PBS for 20 min at room temperature. Cells were then permeabilised with PBS containing 0.1% (v/v) Triton X-100 for 5 min. After 3 washes with PBS, cells were placed in blocking solution (2% (v/v) donkey serum and 0.05% (v/v) Triton X-100 in PBS) for 1 hr. Cells were then incubated overnight at 4 °C with a primary antibody, anti-phosphoDrp1 (Ser616) (Cell Signaling Technology) diluted 1:300 in PBS. Following 3 washes with PBS, cells were incubated for 2 h at room temperature in the dark with a secondary antibody, Alexa Fluor 568 donkey anti-rabbit IgG (Thermo Fisher Scientific) diluted 1:300 in PBS. Cells were again washed and nuclei were counterstained with Hoechst (1 μg/ml) for 15 min, followed by 3 additional PBS washes. Phospho-Drp1 (Ser616) and nuclear staining were detected using the IN Cell 2200 Analyzer (GE Healthcare) with fluorescence excitation and emission settings of 542/597 nm for the Cy3 channel and 390/432.5 nm for the DAPI channel, respectively, using a 40× objective. Imaging was performed using 2D-deconvolution, and four fields per well were acquired. Image analysis was carried out using the INCell Analyzer 1000 Workstation software (GE Healthcare, version 3.7.1) employing Multi Target Analysis parameters as shown in the following table. Fluorescence intensity of cellular components (mitochondria and protein) was quantified by subtracting background intensity from the corresponding cell intensity.

### Confocal microscopy

Cells were seeded onto glass bottom Cellview culture dishes (35 mm diameter, 10 mm height; Greiner Bio-One). Following treatment, cells were washed once and fixed with 4% (w/v) PFA in PBS for 20 min at room temperature. Cells were then washed and permeabilised with 0.1% (v/v) Triton X-100 in PBS for 5 min. This was followed by incubation in blocking buffer containing 2% (v/v) donkey serum and 0.05% (v/v) Triton X-100 in PBS. Primary antibodies against TOM20 (Insight Biotechnology Ltd) and phosphoDrp1 (Ser616; Cell Signalling Technology) were diluted 1:300 in PBS and applied overnight at 4 °C. Cells were then washed and incubated for 2 h at room temperature in the dark with Alexa Fluor 647 donkey anti-mouse IgG (Fisher Scientific Ltd) and Alexa Fluor 568 donkey anti-rabbit IgG (Thermo Fisher Scientific), each diluted 1:300 in PBS. Cell nuclei were counterstained with Hoechst (1 μg/ml) for 15 min. Samples were mounted with Vectashield Hardset and confocal imaging performed using an SP8 Leica confocal microscope. High-resolution images were acquired using a 40× oil immersion objective. Z stack images were collected at 0.1 μm intervals from 3 random fields per sample, with an average of 10 to 30 cells per plane and a zoom factor of 2.00. Data are presented as the average number of values per confocal field, except for mitochondrial network area, which was quantified on a per cell basis. Image analysis was performed using Fiji ImageJ (64-bit version). For quantification of mitochondrial area, images were cropped to isolate individual cells, and the TOMM20 signal set to threshold to determine the mitochondrial area. Colocalization analysis was performed using the Just Another Co-localization Plugin (JACoP) with an identical intensity threshold applied to images. Mitochondrial network morphology was analysed using the Mitochondrial Network Analyzer plugin. Images were converted to binary format, skeletonized, and network parameters were quantified by measuring branches, junctions, and endpoints. Short terminal branches were pruned to simplify the analysis. Mean values for the number of network branches and junctions were measured for each image.

### TEM microscopy

For transmission electron microscopy, treated cells were pelleted and fixed in 2.5% (w/v) glutaraldehyde prepared in 0.1 M cacodylate buffer at 4 °C. Samples were subsequently processed and sectioned to a thickness of 2 nm. Ultrastructural images were acquired using an FEI Tecnai 12 transmission electron microscope operated at 120kV. Low magnification images were collected at 4,800×, and higher magnification images at 13,000× were obtained from selected regions for mitochondrial analysis. Mitochondrial images from five cells per independent experiment were used for deep learning-based training to develop a Modular Image Analysis (MIA) plugin (Figure S4E) for automated detection of mitochondria and cristae. Automated analysis was performed using the trained model with optional manual correction using the MIA plugin (version 1.7.0) in ImageJ (version 1.54f) (58).

### Western blotting

Protein samples were prepared by mixing 20 μg of protein with 6X Laemmli SDS sample loading buffer at 5:1 ratio, by addition of reducing agent (Thermo Fisher) and heat-denaturation at 95 °C for 5 min. Denatured protein samples and a BlueEye pre-stained protein marker (10–234 kDa, Jena Bioscience) were loaded onto either 10% or 4 – 15% Mini-PROTEAN TGX Gels (Bio-Rad). Electrophoresis was performed at 100 to 120 V for 1 h in 1X TRIS-glycine running buffer (10X 250 mM Tris Base, 1.9 M Glycine, pH 7.5) to separate proteins by molecular weight. Proteins were transferred to a PVDF membrane using a Trans-Blot Turbo transfer system (BioRad) with an MP TGX protocol (2.5 A; 25 V; 3 min). Membranes were washed 3 times in TBS containing 0.1% (v/v) Tween 20 (TBS-T) for 5 min each. For total protein normalisation, No-Stain^TM^ Protein Labelling Reagent (Thermo Fisher) was applied according to the manufacturer’s instructions, including a 30 min incubation on a tube roller, followed by 3 washes with MiliQ water. Total protein signals were visualised under UV light illumination (GE Healthcare, USA). Membranes were then incubated in 5% (w/v) skimmed milk in TBST-T blocking solution for 1 h at room temperature before overnight incubation at 4 °C with primary antibody against OPA1 (Proteintech; 27733-1-AP) at a 1:1000 dilution in 1% (w/v) BSA in TBS-T. Following 3 washes in TBS-T, membranes were incubated with horseradish peroxidase conjugated secondary antibody (anti-rabbit IgG, Cell Signalling Technology, 7074P2) diluted 1:10,000 in 1% (w/v) BSA in TBS-T for 1 h at room temperature.

Excess antibody was removed by washing 3 times in TBS-T. Chemiluminescent detection was performed using ECL substrate (Bio-rad) incubated on the membrane for 5 min. Protein bands were visualised using an Amersham imager 600 system (GE Healthcare).

### Mitochondrial membrane potential assay

Cells were seeded in black-walled 96-well plates (Corning 3904 or Greiner 655090). After 24 h of drug treatment, mitochondrial membrane potential was disrupted using CCCP during the final 2 h of incubation. Following the manufacturer’s protocol, the culture medium was removed and replaced with staining solution containing the image-iT^TM^ Tetramethylrhodamine (TMRM) reagent (Thermo Fisher Scientific) at a final concentration of 200 nM. Cells were incubated with TMRM at 37 °C for 2 h. Fluorescence was then measured using the IN Cell Analyzer 2200 (GE Healthcare) with excitation and emission settings of 542 and 597 nm, respectively through Cy3 channel and a 40X objective. Images were acquired using 2D-deconvolution, with four fields captured per well. Data were quantified using the IN Cell Analyzer 1000 Workstation software (GE Healthcare, version 3.7.1).

### Mitochondrial DNA copy number

Genomic DNA was isolated from H4 EGFP-Parkin neuroglioma cells following treatment with rotenone for 24 h or CCCP for 6 h in the presence of AZD5438 or vehicle control (DMSO). Cells were cultured in 6 well plates, harvested, and pelleted before washing once with PBS. DNA extraction was performed using the Wizard Genomic DNA Purification Kit (Promega) according to the manufacturer’s protocol for tissue culture cells. Purified DNA samples were stored at −20°C until further analysis.

*DNA quantification:* Genomic DNA concentration and purity were assessed using an Implen NanoPhotometer (GeneFlow). A 1 μl aliquot of each sample was analysed. Samples were included only if they met established quality criteria, defined as an A260/A280 ratio of at least 1.8 and an A260/A230 ratio between 2.0 and 2.2.

Genomic DNA used for quantitative PCR was diluted 1:10. Reactions were performed in triplicate for each target gene. Data were analysed using *Homo sapiens* samples without a standard curve. Mitochondrial DNA content was calculated relative to nuclear DNA by normalisation to *ACTB*. The qPCR master mix contained Power SYBR Green (ThermoFisher Scientific), forward and reverse primers at a final concentration of 400 nM, and 3 ng of template DNA per reaction. Amplification was carried out on an Applied Biosystems StepOnePlus^TM^ Real-Time PCR System (Thermo Fisher Scientific) using the comparative C_T_ (ΔΔC_T_) method with the following programme: initial denaturation at 95 °C for 10 min, followed by 40 cycles of denaturation at 95 °C for 15 s, and annealing/extension at 60 °C for 1 min. Primer sequences (Sigma-Aldrich) (1. ACTB: ACCCACACTGTGCCCATCTAC /TCGGTGAGGATCTTCATGAGGTA: 2. COX1: TTCGCCGACCGTTGACTATTCTCT / AAGATTATTACAAATGCATGGGC) and their specificity were confirmed using NCBI BLAST.

### Kinase assay

A kinase assay using PamGene technology was used to quantify protein kinase activity through phosphorylation of specific peptide sequences. Following an initial optimisation step performed with PamChip arrays to ensure assay quality, 7.5 µg of protein lysate per sample was used for protein tyrosine kinase (PTK) assays, and 2.0 µg per sample was used for serine threonine kinase (STK) assays. PTK and STK PamChip assays were conducted independently using the standard protocol supplied by by PamGene on the PamStation^®^12. Raw fluorescence and kinetic data generated by Evolve software were provided to the PamGene’s specialist for downstream analysis and statistical evaluation. Final reports and supporting documentation were returned together with a quality assessment of the dataset based on PamGene’s Quality Control criteria.

### *In vivo* rotenone model of PD

#### Experimental animals

All animal experiments were conducted in accordance with the Animals (Scientific Procedures) Act (1989) under a UK Home Office Project Licence and were approved by the University of Bristol Animal Welfare and Ethical Review Board. Adult male and female C57BL/6J mice aged 8 weeks and weighing 15 to 25 g were used..

#### Drug administration (AZD5438 and Rotenone)

Animals (n=4) were randomly assigned to four experimental groups: Group 1 control mice; Group 2, AZD5438 (Bio-Techne 3968) at 10 mg/kg; Group 3, rotenone (Sigma-Aldrich R8875) at 10 mg/kg; Group 4, AZD5438 at 10 mg/kg in combination with rotenone at either 10 or 5 mg/kg. Drug and toxin stock solutions were prepared in dimethyl sulfoxide (DMSO; Merck Life Science UK Limited, D2438), and olive oil (Sigma-Aldrich, O1514) was used as the vehicle for intraperitoneal (IP) administration. AZD5438 (10 mg /kg) was administered to Groups 2 and 4 on Day 1. Rotenone was administered once daily from Day 2 to Day 7 to groups 3 and 4. The experimental duration was 7 consecutive days (Figure S6A). Control mice were sacrificed on Day 1. All other animals were sacrificed at the end of the experimental period, and brains were collected for immunohistochemistry analyses. All animals were terminally anaesthetised using sodium pentobarbital (50 mg/kg) administered by intraperitoneal injection. Once anaesthesia was confirmed, transcardial perfusion was performed by injection of phosphate buffered saline (PBS). Mouse brains were then fixed in 4% (w/v) PFA for 24 hours at 4 °C and transferred into a 30% (w/v) sucrose solution.

#### Cryosectioning and storage

Fixed mouse brains were embedded in optimal cutting temperature (OCT) embedding matrix (CellPath), rapidly frozen, and cryosectioned at −20 °C using a CryoStar NX50 cryostat (Epredia). Brains were sectioned coronally (40 µm) and free-floating sections collected in PBS in 24-well plates and subsequently transferred to an antifreeze storage solution containing 30% [v/v] ethylene glycol (Sigma); (30% [v/v] glycerol (Sigma); 3.8mM Na_2_HPO_4_ (Sigma); 1.3mM NaH_2_PO_4_ (Sigma); 0.01% [w/v] NaN_3_ (Sigma)) and stored at −20 °C.

### Immunohistochemistry

#### DAB staining on free-floating sections

Free-floating sections were washed in Tris-HCl buffered saline (TBS; 50 mM Tris-HCl, 150 mM NaCl, pH 7.4 containing 0.1% Triton X-100 (TBS-T) and endogenous peroxidase activity was quenched by incubation in BLOXALL blocking solution (Vector Laboratories, SP-6000-100) for 10 min. After washing in TBS-T, sections were incubated overnight at 4 °C in blocking solution containing 10% (v/v) normal goat serum (NGS) and 2% (w/v) bovine serum albumin (BSA). Sections were incubated with the primary antibody anti-Tyrosine Hydroxylase (AP Chicken Polyclonal; Sigma Aldrich AB9702) at a dilution of 1:1000 overnight at 4 °C, followed by incubation with the secondary antibody biotinylated anti-chicken IgG raised in goat (Vector Laboratories BA-9010) at a dilution of 1:400 overnight at 4 °C. After washing in TBS-T, sections were treated with horseradish peroxidase biotin complexes for 30 min following the Vectastain ELITE ABC Kit protocol (Standard, Vector Laboratories PK-6100), then washed in TBS and TNS. Chromogenic development was performed using ImmPACT^®^ HRP substrate, 3,3′-Diaminobenzidine (DAB) Substrate Kit, Peroxidase (Vector Laboratories SK-4105). Colour development was monitored visually and typically appeared within 30 s to 2 min on an orbital shaker. Sections were washed in distilled water, mounted on Superfrost Plus slides (Thermo), and air dried. Stained coronal sections were dehydrated through graded ethanol, cleared in xylene, and coverslipped with Dibutylphthalate Polystyrene Xylene (DPX) mounting medium. Slices were imaged using an Olympus VS200 slide scanner. Cell counting was performed in ImageJ using the cell counting plugin from Kurt De Vos (University of Sheffield). Striatal TH relative optical density (ROD) was quantified by converting images to 8-bit grayscale and applying the following formula ROD = log_10_ (reference intensity/region intensity)

#### Haematoxylin and eosin (H&E) staining

Sections were stained with haematoxylin for 5 min, followed by a brief wash in tap water. They were differentiated in acid alcohol (1% hydrochloric acid in 70% industrial methylated spirit) and washed until the background cleared and nuclei were distinctly stained. Sections were then blued in Scott’s tap water (water, magnesium sulfate, and sodium bicarbonate). Eosin staining was applied for 10 s and sections were washed in tap water. Stained coronal sections on coverslips were dehydrated through graded alcohols, cleared in xylene, and mounted with DPX, then allowed to air dry. Brain slices were examined under a light microscope and digitally scanned using the Olympus VS200 slide scanner. Scanned images were managed and processed in QuPath based on ImageJ/Fiji developed and maintained by Dr. Peter Bankhead and colleagues at the University of Edinburgh.

### Statistical analysis

Prior to statistical analysis, the distribution of all datasets was assessed using the Shapiro-Wilk normality test, which is appropriate for small sample sizes. Statistical analyses were conducted on experiments that included a minimum of 3 independent experiments or biological replicates (n=3). All statistical analyses were performed and presented using GraphPad Prism (version 10.0.0). For comparisons between two groups, an unpaired, two-tailed Student’s t-test was applied. When comparing more than two groups with a single factor as a source of variance, data were analysed using one-way analysis of variance (ANOVA) followed by Dunnett’s post-hoc test when comparisons were made against a control group. Comparisons among multiple groups with two factors (variables) were conducted using two-way ANOVA, while those involving three factors were analysed using three-way ANOVA, followed by appropriate post hoc tests. Relationships between two sets of parametric data were analysed using Pearson’s correlation tests. Statistical significance in the figures is indicated as p < 0.05 (\**), p* < 0.01 (\***\***), p < 0.001 (***), and p < 0.0001 (****), with p > 0.05 denoted as not significant (ns). Exact p values for each comparison are provided in the figure legends.

## Acknowledgments

We are grateful to the Wolfson Bioimaging Facility at the University of Bristol, including Dr. Stephen Cross, Dr. Chris Neal, and Dr. Lorna. We thank Dr. Savithri Rangarajan for data analysis and statistics of kinase study using PamGene technology.

This work was supported by Parkinson’s UK Grant K1411 (to J. B. U.), Biotechnology and Biological Sciences Research Council Grants BB/J016489/1 and BB/R017883/1 (to J. B. U.) and we gratefully acknowledge funding of a fellowship to NIFMA by the People’s Trust Council / Majlis Amanah Rakyat (MARA) and the government of Malaysia.

## Author contributions

Nur Izzah Azhar: drafted work. design, acquisition, analysis and interpretation of data.

Gongyu Shi: drafted work. design, acquisition, analysis and interpretation of data.

Iuliana Macovetchi: acquisition, analysis and interpretation of data.

Tanvi Khokhawat: acquisition, analysis and interpretation of data.

Kevin Kemp: drafted work, design, analysis and interpretation of data.

Cordero-Llana: drafted work, design, analysis and interpretation of data.

James B. Uney: drafted work, design, acquisition, analysis and interpretation of data

## REFERENCES

1. Chen C, McDonald D, Blain A, Mossman E, Atkin K, Marusich MF, et al. Parkinson’s disease neurons exhibit alterations in mitochondrial quality control proteins. NPJ Parkinsons Dis. 2023;9(1):120. Epub 20230808. doi: 10.1038/s41531-023-00564-3. PubMed PMID: 37553379; PubMed Central PMCID: PMCPMC10409763.

2. Kuhlbrandt W. Structure and function of mitochondrial membrane protein complexes. BMC Biol. 2015;13:89. Epub 2015/10/31. doi: 10.1186/s12915-015-0201-x. PubMed PMID: 26515107; PubMed Central PMCID: PMCPMC4625866.

3. Miyazono Y, Hirashima S, Ishihara N, Kusukawa J, Nakamura KI, Ohta K. Uncoupled mitochondria quickly shorten along their long axis to form indented spheroids, instead of rings, in a fission-independent manner. Sci Rep. 2018;8(1):350. Epub 2018/01/13. doi: 10.1038/s41598-017-18582-6. PubMed PMID: 29321618; PubMed Central PMCID: PMCPMC5762872.

4. Kosic M, Paunovic V, Ristic B, Mircic A, Bosnjak M, Stevanovic D, et al. 3-Methyladenine prevents energy stress-induced necrotic death of melanoma cells through autophagy-independent mechanisms. J Pharmacol Sci. 2021;147(1):156–67. Epub 2021/07/24. doi: 10.1016/j.jphs.2021.06.003. PubMed PMID: 34294367.

5. Anglade P, Vyas S, Hirsch EC, Agid Y. Apoptosis in dopaminergic neurons of the human substantia nigra during normal aging. Histol Histopathol. 1997;12(3):603–10. Epub 1997/07/01. PubMed PMID: 9225140.

6. Daum B, Walter A, Horst A, Osiewacz HD, Kuhlbrandt W. Age-dependent dissociation of ATP synthase dimers and loss of inner-membrane cristae in mitochondria. Proc Natl Acad Sci U S A. 2013;110(38):15301–6. Epub 2013/09/06. doi: 10.1073/pnas.1305462110. PubMed PMID: 24006361; PubMed Central PMCID: PMCPMC3780843.

7. Short KR, Bigelow ML, Kahl J, Singh R, Coenen-Schimke J, Raghavakaimal S, et al. Decline in skeletal muscle mitochondrial function with aging in humans. Proc Natl Acad Sci U S A. 2005;102(15):5618–23. Epub 2005/04/01. doi: 10.1073/pnas.0501559102. PubMed PMID: 15800038; PubMed Central PMCID: PMCPMC556267.

8. He B, Yu H, Liu S, Wan H, Fu S, Liu S, et al. Mitochondrial cristae architecture protects against mtDNA release and inflammation. Cell Rep. 2022;41(10):111774. Epub 2022/12/09. doi: 10.1016/j.celrep.2022.111774. PubMed PMID: 36476853.

9. Lopez-Otin C, Blasco MA, Partridge L, Serrano M, Kroemer G. Hallmarks of aging: An expanding universe. Cell. 2023;186(2):243–78. Epub 2023/01/05. doi: 10.1016/j.cell.2022.11.001. PubMed PMID: 36599349.

10. Chen W, Zhao H, Li Y. Mitochondrial dynamics in health and disease: mechanisms and potential targets. Signal Transduct Target Ther. 2023;8(1):333. Epub 2023/09/06. doi: 10.1038/s41392-023-01547-9. PubMed PMID: 37669960; PubMed Central PMCID: PMCPMC10480456.

11. Jahani-Asl A, Huang E, Irrcher I, Rashidian J, Ishihara N, Lagace DC, et al. CDK5 phosphorylates DRP1 and drives mitochondrial defects in NMDA-induced neuronal death. Hum Mol Genet. 2015;24(16):4573–83. Epub 2015/05/24. doi: 10.1093/hmg/ddv188. PubMed PMID: 26002103; PubMed Central PMCID: PMCPMC4512627.

12. Manczak M, Reddy PH. Abnormal interaction between the mitochondrial fission protein Drp1 and hyperphosphorylated tau in Alzheimer’s disease neurons: implications for mitochondrial dysfunction and neuronal damage. Hum Mol Genet. 2012;21(11):2538–47. Epub 2012/03/01. doi: 10.1093/hmg/dds072. PubMed PMID: 22367970; PubMed Central PMCID: PMCPMC3349426.

13. Francy CA, Clinton RW, Frohlich C, Murphy C, Mears JA. Cryo-EM Studies of Drp1 Reveal Cardiolipin Interactions that Activate the Helical Oligomer. Sci Rep. 2017;7(1):10744. Epub 2017/09/08. doi: 10.1038/s41598-017-11008-3. PubMed PMID: 28878368; PubMed Central PMCID: PMCPMC5587723.

14. Liu R, Chan DC. OPA1 and cardiolipin team up for mitochondrial fusion. Nat Cell Biol. 2017;19(7):760–2. Epub 2017/06/20. doi: 10.1038/ncb3565. PubMed PMID: 28628085; PubMed Central PMCID: PMCPMC5757513.

15. Liu YJ, McIntyre RL, Janssens GE, Houtkooper RH. Mitochondrial fission and fusion: A dynamic role in aging and potential target for age-related disease. Mech Ageing Dev. 2020;186:111212. Epub 2020/02/06. doi: 10.1016/j.mad.2020.111212. PubMed PMID: 32017944.

16. Budd SL, Tenneti L, Lishnak T, Lipton SA. Mitochondrial and extramitochondrial apoptotic signaling pathways in cerebrocortical neurons. Proc Natl Acad Sci U S A. 2000;97(11):6161–6. Epub 2000/05/17. doi: 10.1073/pnas.100121097. PubMed PMID: 10811898; PubMed Central PMCID: PMCPMC18575.

17. Zhang Y, Miao Y, Tan J, Chen F, Lei P, Zhang Q. Identification of mitochondrial related signature associated with immune microenvironment in Alzheimer’s disease. J Transl Med. 2023;21(1):458. Epub 2023/07/12. doi: 10.1186/s12967-023-04254-9. PubMed PMID: 37434203; PubMed Central PMCID: PMCPMC10334674.

18. Garza-Lombo C, Schroder A, Reyes-Reyes EM, Franco R. mTOR/AMPK signaling in the brain: Cell metabolism, proteostasis and survival. Curr Opin Toxicol. 2018;8:102–10. Epub 2018/11/13. doi: 10.1016/j.cotox.2018.05.002. PubMed PMID: 30417160; PubMed Central PMCID: PMCPMC6223325.

19. Nix P, Hisamoto N, Matsumoto K, Bastiani M. Axon regeneration requires coordinate activation of p38 and JNK MAPK pathways. Proc Natl Acad Sci U S A. 2011;108(26):10738–43. Epub 2011/06/15. doi: 10.1073/pnas.1104830108. PubMed PMID: 21670305; PubMed Central PMCID: PMCPMC3127873.

20. Shi G, Scott H, Azhar N, Gialeli A, Clennell B, Lee KS, et al. AZD5438 a GSK-3a/b and CDK inhibitor is antiapoptotic modulates mitochondrial activity and protects human neurons from mitochondrial toxins. Sci Rep. 2023;13(1):8334. Epub 20230523. doi: 10.1038/s41598-023-35480-2. PubMed PMID: 37221196; PubMed Central PMCID: PMCPMC10205901.

21. Hati S, Zallocchi M, Hazlitt R, Li Y, Vijayakumar S, Min J, et al. AZD5438-PROTAC: A selective CDK2 degrader that protects against cisplatin- and noise-induced hearing loss. Eur J Med Chem. 2021;226:113849. Epub 2021/09/25. doi: 10.1016/j.ejmech.2021.113849. PubMed PMID: 34560429; PubMed Central PMCID: PMCPMC8608744.

22. Scott HL, Buckner N, Fernandez-Albert F, Pedone E, Postiglione L, Shi G, et al. A dual druggable genome-wide siRNA and compound library screening approach identifies modulators of parkin recruitment to mitochondria. J Biol Chem. 2020;295(10):3285–300. Epub 2020/01/09. doi: 10.1074/jbc.RA119.009699. PubMed PMID: 31911436; PubMed Central PMCID: PMCPMC7062187.

23. Otera H, Miyata N, Kuge O, Mihara K. Drp1-dependent mitochondrial fission via MiD49/51 is essential for apoptotic cristae remodeling. J Cell Biol. 2016;212(5):531–44. Epub 2016/02/24. doi: 10.1083/jcb.201508099. PubMed PMID: 26903540; PubMed Central PMCID: PMCPMC4772499.

24. Smirnova E, Griparic L, Shurland DL, van der Bliek AM. Dynamin-related protein Drp1 is required for mitochondrial division in mammalian cells. Mol Biol Cell. 2001;12(8):2245–56. Epub 2001/08/22. doi: 10.1091/mbc.12.8.2245. PubMed PMID: 11514614; PubMed Central PMCID: PMCPMC58592.

25. Nag S, Szederkenyi K, Yip CM, McQuibban GA. Protocol for evaluating mitochondrial morphology changes in response to CCCP-induced stress through open-source image processing software. STAR Protoc. 2023;4(4):102745. Epub 2023/12/01. doi: 10.1016/j.xpro.2023.102745. PubMed PMID: 38039137; PubMed Central PMCID: PMCPMC10711225.

26. Hu C, Shu L, Huang X, Yu J, Li L, Gong L, et al. OPA1 and MICOS Regulate mitochondrial crista dynamics and formation. Cell Death Dis. 2020;11(10):940. Epub 2020/11/02. doi: 10.1038/s41419-020-03152-y. PubMed PMID: 33130824; PubMed Central PMCID: PMCPMC7603527.

27. Kuznetsov AV, Javadov S, Margreiter R, Grimm M, Hagenbuchner J, Ausserlechner MJ. Structural and functional remodeling of mitochondria as an adaptive response to energy deprivation. Biochim Biophys Acta Bioenerg. 2021;1862(6):148393. Epub 2021/02/08. doi: 10.1016/j.bbabio.2021.148393. PubMed PMID: 33549532; PubMed Central PMCID: PMCPMC9022200.

28. Canovas B, Nebreda AR. Diversity and versatility of p38 kinase signalling in health and disease. Nat Rev Mol Cell Biol. 2021;22(5):346–66. Epub 2021/01/29. doi: 10.1038/s41580-020-00322-w. PubMed PMID: 33504982; PubMed Central PMCID: PMCPMC7838852 modulate p38alpha autophosphorylation (WO2020120576). A.R.N. is a named inventor on this application. B.C. declares no competing interests.

29. Pellarin I, Dall’Acqua A, Favero A, Segatto I, Rossi V, Crestan N, et al. Cyclin-dependent protein kinases and cell cycle regulation in biology and disease. Signal Transduct Target Ther. 2025;10(1):11. Epub 2025/01/13. doi: 10.1038/s41392-024-02080-z. PubMed PMID: 39800748; PubMed Central PMCID: PMCPMC11734941.

30. Papadopoli D, Pollak M, Topisirovic I. The role of GSK3 in metabolic pathway perturbations in cancer. Biochim Biophys Acta Mol Cell Res. 2021;1868(8):119059. Epub 2021/05/15. doi: 10.1016/j.bbamcr.2021.119059. PubMed PMID: 33989699.

31. Innos J, Hickey MA. Using Rotenone to Model Parkinson’s Disease in Mice: A Review of the Role of Pharmacokinetics. Chem Res Toxicol. 2021;34(5):1223–39. Epub 2021/05/08. doi: 10.1021/acs.chemrestox.0c00522. PubMed PMID: 33961406.

32. Kashatus JA, Nascimento A, Myers LJ, Sher A, Byrne FL, Hoehn KL, et al. Erk2 phosphorylation of Drp1 promotes mitochondrial fission and MAPK-driven tumor growth. Mol Cell. 2015;57(3):537–51. Epub 2015/02/07. doi: 10.1016/j.molcel.2015.01.002. PubMed PMID: 25658205; PubMed Central PMCID: PMCPMC4393013.

33. Kiryu-Seo S, Tamada H, Kato Y, Yasuda K, Ishihara N, Nomura M, et al. Mitochondrial fission is an acute and adaptive response in injured motor neurons. Sci Rep. 2016;6:28331. Epub 2016/06/21. doi: 10.1038/srep28331. PubMed PMID: 27319806; PubMed Central PMCID: PMCPMC4913268.

34. Amartuvshin O, Lin CH, Hsu SC, Kao SH, Chen A, Tang WC, et al. Aging shifts mitochondrial dynamics toward fission to promote germline stem cell loss. Aging Cell. 2020;19(8):e13191. Epub 2020/07/16. doi: 10.1111/acel.13191. PubMed PMID: 32666649; PubMed Central PMCID: PMCPMC7431834.

35. Araujo APB, Vargas G, Hayashide LS, Matias I, Andrade CBV, de Carvalho JJ, et al. Aging promotes an increase in mitochondrial fragmentation in astrocytes. Front Cell Neurosci. 2024;18:1496163. Epub 2024/12/20. doi: 10.3389/fncel.2024.1496163. PubMed PMID: 39703460; PubMed Central PMCID: PMCPMC11655212.

36. Lin Y, Wang D, Li B, Wang J, Xu L, Sun X, et al. Targeting DRP1 with Mdivi-1 to correct mitochondrial abnormalities in ADOA+ syndrome. JCI Insight. 2024;9(15). Epub 2024/06/25. doi: 10.1172/jci.insight.180582. PubMed PMID: 38916953; PubMed Central PMCID: PMCPMC11383607.

37. Rios L, Pokhrel S, Li SJ, Heo G, Haileselassie B, Mochly-Rosen D. Targeting an allosteric site in dynamin-related protein 1 to inhibit Fis1-mediated mitochondrial dysfunction. Nat Commun. 2023;14(1):4356. Epub 2023/07/20. doi: 10.1038/s41467-023-40043-0. PubMed PMID: 37468472; PubMed Central PMCID: PMCPMC10356917 application (PCT/US2023/061879) on small molecules described in this study. The remaining authors declare no competing interests.

38. Torcasio R, Gallo Cantafio ME, Veneziano C, De Marco C, Ganino L, Valentino I, et al. Targeting of mitochondrial fission through natural flavanones elicits anti-myeloma activity. J Transl Med. 2024;22(1):208. Epub 2024/02/28. doi: 10.1186/s12967-024-05013-0. PubMed PMID: 38413989; PubMed Central PMCID: PMCPMC10898065.

39. Mopert K, Hajek P, Frank S, Chen C, Kaufmann J, Santel A. Loss of Drp1 function alters OPA1 processing and changes mitochondrial membrane organization. Exp Cell Res. 2009;315(13):2165–80. Epub 2009/05/05. doi: 10.1016/j.yexcr.2009.04.016. PubMed PMID: 19409380.

40. Stefely JA, Reidenbach AG, Ulbrich A, Oruganty K, Floyd BJ, Jochem A, et al. Mitochondrial ADCK3 employs an atypical protein kinase-like fold to enable coenzyme Q biosynthesis. Mol Cell. 2015;57(1):83–94. Epub 2014/12/17. doi: 10.1016/j.molcel.2014.11.002. PubMed PMID: 25498144; PubMed Central PMCID: PMCPMC4289473.

41. Foti SC, Hargreaves I, Carrington S, Kiely AP, Houlden H, Holton JL. Cerebral mitochondrial electron transport chain dysfunction in multiple system atrophy and Parkinson’s disease. Sci Rep. 2019;9(1):6559. Epub 2019/04/27. doi: 10.1038/s41598-019-42902-7. PubMed PMID: 31024027; PubMed Central PMCID: PMCPMC6484105.

42. Zhang M, Zhang L, Hei R, Li X, Cai H, Wu X, et al. CDK inhibitors in cancer therapy, an overview of recent development. Am J Cancer Res. 2021;11(5):1913–35. Epub 2021/06/08. PubMed PMID: 34094661; PubMed Central PMCID: PMCPMC8167670.

43. Ghafouri-Fard S, Khoshbakht T, Hussen BM, Dong P, Gassler N, Taheri M, et al. A review on the role of cyclin dependent kinases in cancers. Cancer Cell Int. 2022;22(1):325. Epub 2022/10/22. doi: 10.1186/s12935-022-02747-z. PubMed PMID: 36266723; PubMed Central PMCID: PMCPMC9583502.

44. Zhang J, Cicero SA, Wang L, Romito-Digiacomo RR, Yang Y, Herrup K. Nuclear localization of Cdk5 is a key determinant in the postmitotic state of neurons. Proc Natl Acad Sci U S A. 2008;105(25):8772–7. Epub 2008/06/14. doi: 10.1073/pnas.0711355105. PubMed PMID: 18550843; PubMed Central PMCID: PMCPMC2438417.

45. Lopez-Tobon A, Villa CE, Cheroni C, Trattaro S, Caporale N, Conforti P, et al. Human Cortical Organoids Expose a Differential Function of GSK3 on Cortical Neurogenesis. Stem Cell Reports. 2019;13(5):847–61. Epub 2019/10/15. doi: 10.1016/j.stemcr.2019.09.005. PubMed PMID: 31607568; PubMed Central PMCID: PMCPMC6893153.

46. Iba M, Kim C, Kwon S, Szabo M, Horan-Portelance L, Peer CJ, et al. Inhibition of p38alpha MAPK restores neuronal p38gamma MAPK and ameliorates synaptic degeneration in a mouse model of DLB/PD. Sci Transl Med. 2023;15(695):eabq6089. Epub 2023/05/10. doi: 10.1126/scitranslmed.abq6089. PubMed PMID: 37163617.

47. Chi H, Barry SP, Roth RJ, Wu JJ, Jones EA, Bennett AM, et al. Dynamic regulation of pro- and anti-inflammatory cytokines by MAPK phosphatase 1 (MKP-1) in innate immune responses. Proc Natl Acad Sci U S A. 2006;103(7):2274–9. Epub 2006/02/08. doi: 10.1073/pnas.0510965103. PubMed PMID: 16461893; PubMed Central PMCID: PMCPMC1413743.

48. Kralova J, Dvorak M, Koc M, Kral V. p38 MAPK plays an essential role in apoptosis induced by photoactivation of a novel ethylene glycol porphyrin derivative. Oncogene. 2008;27(21):3010–20. Epub 2007/12/07. doi: 10.1038/sj.onc.1210960. PubMed PMID: 18059338.

49. Yin L, Zhou J, Li T, Wang X, Xue W, Zhang J, et al. Inhibition of the dopamine transporter promotes lysosome biogenesis and ameliorates Alzheimer’s disease-like symptoms in mice. Alzheimers Dement. 2023;19(4):1343–57. Epub 2022/09/22. doi: 10.1002/alz.12776. PubMed PMID: 36130073.

50. Navarro-Romero A, Fernandez-Gonzalez I, Riera J, Montpeyo M, Albert-Bayo M, Lopez-Royo T, et al. Lysosomal lipid alterations caused by glucocerebrosidase deficiency promote lysosomal dysfunction, chaperone-mediated-autophagy deficiency, and alpha-synuclein pathology. NPJ Parkinsons Dis. 2022;8(1):126. Epub 2022/10/07. doi: 10.1038/s41531-022-00397-6. PubMed PMID: 36202848; PubMed Central PMCID: PMCPMC9537323.

51. Zimprich A, Biskup S, Leitner P, Lichtner P, Farrer M, Lincoln S, et al. Mutations in LRRK2 cause autosomal-dominant parkinsonism with pleomorphic pathology. Neuron. 2004;44(4):601–7. Epub 2004/11/16. doi: 10.1016/j.neuron.2004.11.005. PubMed PMID: 15541309.

52. Boss DS, Schwartz GK, Middleton MR, Amakye DD, Swaisland H, Midgley RS, et al. Safety, tolerability, pharmacokinetics and pharmacodynamics of the oral cyclin-dependent kinase inhibitor AZD5438 when administered at intermittent and continuous dosing schedules in patients with advanced solid tumours. Ann Oncol. 2010;21(4):884–94. Epub 2009/10/15. doi: 10.1093/annonc/mdp377. PubMed PMID: 19825886; PubMed Central PMCID: PMCPMC2844945.

